# Retention Using Selective Hooks (RUSH) reveals dense granule trafficking dynamics in *Toxoplasma gondii*

**DOI:** 10.64898/2026.12.18.775247

**Authors:** Camille S. Pearce, Michael B. Griffith, Aoife T. Heaslip

## Abstract

Toxoplasma gondii is an intracellular protozoan parasite that relies on three specialized secretory organelles, micronemes, rhoptries, and dense granules, for host cell invasion, intracellular survival, and egress. Proteins destined for these organelles are synthesized in the endoplasmic reticulum (ER) and trafficked through the endomembrane system, yet the kinetics and regulatory mechanisms underlying this process remain poorly understood. To enable direct visualization of secretory trafficking in live parasites, we adapted the Retention Using Selective Hooks (RUSH) system for use in T. gondii. This biotin-dependent approach allows fluorescently tagged cargo to be retained in the ER and synchronously released upon biotin addition, facilitating real-time analysis of cargo transport. As a proof of concept, we applied the system to a dense granule cargo marker. Following release from the ER, cargo accumulated at the Golgi within 10-20 minutes before appearing in cytosolic vesicles and subsequently being secreted. Disruption of Golgi function by Brefeldin A treatment or depletion of the cis-Golgi-associated protein TGIF impaired cargo exit from the ER. These findings establish RUSH as a powerful tool for studying secretory protein trafficking in T. gondii and provide a framework for future analyses of microneme and rhoptry transport pathways.

**Significance Statement:**

- Secretory organelles are essential for *Toxoplasma gondii* infection, but the dynamics of protein trafficking through the parasite endomembrane system remain poorly understood.
- We adapted the RUSH system for *T. gondii*, enabling synchronized cargo release and live-cell imaging of trafficking from the ER to the Golgi, secretory vesicles, and ultimately secretion into the parasitophorous vacuole. Golgi disruption blocked cargo export from the ER.
- This tool provides a powerful platform for studying secretory pathways and identifying factors required for organelle biogenesis, protein trafficking, and parasite virulence.

## Introduction

Trafficking through the endomembrane system is an essential process in all eukaryotic cells. Secretory protein trafficking begins with protein synthesis and translocation into the endoplasmic reticulum (ER), where proteins are folded and proteolytically processed before transport to the Golgi (Barlowe and Miller, 2013; Braakman and Hebert, 2013; Schlacht et al., 2014). Within the Golgi, proteins are post-translationally modified, sorted and packed into vesicles for transport and delivery to a variety of subcellular compartments (Glick and Nakano, 2009). Cargo also enters the endomembrane system through internalization at the cell surface by endocytosis. Protein movement through these highly interconnected cellular compartments relies on a wide range signaling and cytoskeletal proteins, including membrane receptors, molecular motors, vesicle tethering and fusion machinery, and coat proteins such as clathrin, COPI and COPII complexes (Arora and Damme, 2021; Bonifacino and Glick, 2004; Cai et al., 2007).

*Toxoplasma gondii* is an obligate intracellular protozoan parasite with a polarized endomembrane system that is required for the formation of three secretory organelles called micronemes, rhoptries, and dense granules, which are essential for different stages of the parasite’s lytic cycle. Microneme proteins (MICs) and rhoptry proteins (ROPs) facilitate host cell invasion, while ROPs and dense granule proteins (GRAs) contribute to the establishment and maintenance of the intracellular environment required for intracellular survival and replication. MICs also contribute to parasite egress from infected host cells (Besteiro et al., 2020). Accurate trafficking of proteins to these organelles is therefore essential for parasite survival. Genetic disruption and overexpression studies have identified numerous factors required for protein trafficking and secretory organelle biogenesis (Breinich et al., 2009; Chaturvedi et al., 1999; Karsten et al., 1998; Kremer et al., 2013b; Pieperhoff et al., 2013; Sloves et al., 2012; Tagoe et al., 2024; Venugopal and Marion, 2018). While these studies have revealed key components of the trafficking machinery, the resulting protein mislocalization phenotypes are static snapshots obtained at discrete time points after protein disruption. Consequently, they offer limited insight into the dynamic nature of cargo transport, including the sequence and timing of intercompartmental movement and the rates at which cargo traverses the endomembrane system.

To investigate the dynamics of secretory protein trafficking in *T. gondii* we adapted the Retention Using Selective Hooks (RUSH) system, originally developed in mammalian cells, to enable synchronized release and visualization of secretory cargo from the ER (Boncompain et al., 2012; Glashauser et al., 2023; Pacheco-Fernandez et al., 2021; Uehara et al., 2025). The RUSH system relies on the reversible interaction between a streptavidin-based hook localized to a donor compartment and a cargo protein containing streptavidin-binding protein (SBP) and fluorescent protein tags. In the absence of biotin, the interaction between the hook and the SBP-tagged cargo prevents the cargo from exiting the donor compartment. Addition of biotin competitively disrupts this interaction, allowing synchronized release of the retained cargo and subsequent visualization of its movement through the secretory pathway (**Fig. 1A**). This approach provides temporal control over cargo release and enables visualization of protein trafficking in real time.

**Figure 1:**
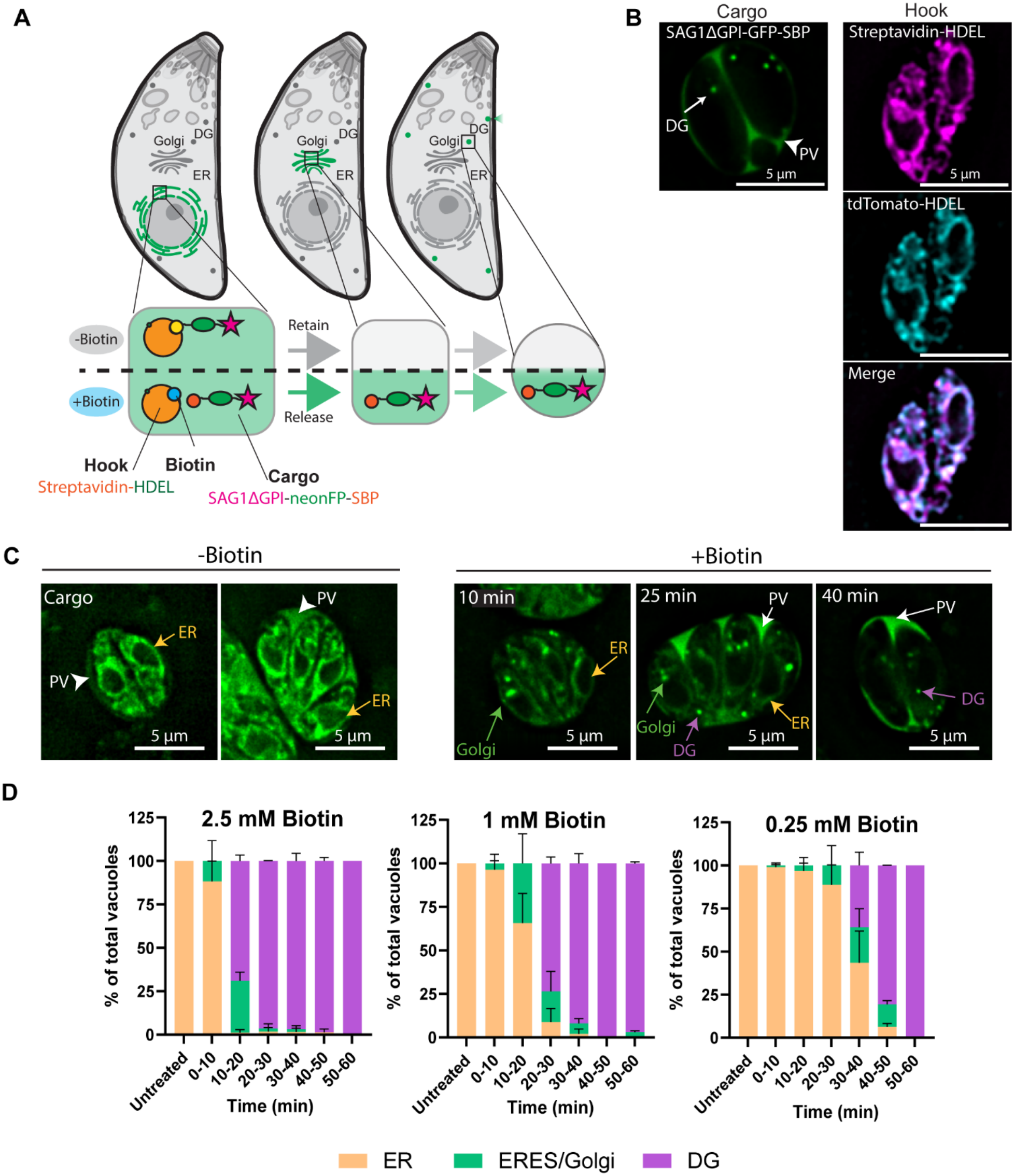
Adaptation of the RUSH trafficking system to *T. gondii*. (A) Schematic overview of RUSH system consisting of a Hook (streptavidin fused to the ER retention motif HDEL) and the dense granule cargo reporter (SAG1ΔGPI fused to a mNeonGreen and SBP). Upon biotin addition, cargo is released from the ER and traffics to the dense granules for secretion (PV). (B) *Left:* Cargo construct expressed without the streptavidin hook localizes to dense granules (arrow) and the PV (arrowhead). *Right:* The hook localizes in the ER with the ER marker tdTomato-HDEL. (C) Co-expression of the cargo and hook constructs results in cargo retention in the ER (yellow arrow) under biotin-depleted conditions (-Biotin). In some vacuoles, cargo is visible in the PV (arrowhead). Following biotin addition, cargo exits the ER and accumulates at the apical side of the nucleus in what is likely the ERES and/or Golgi (green arrow). Later, RUSH cargo is visible in cytosolic puncta, presumably dense granule vesicles (purple arrow) and secretion into the PV within 60 minutes. (D) Time course of cargo release from the ER following the addition of different concentrations of exogenous biotin. The percentage of vacuoles with cargo localized to the ER, ERES/Golgi, or DG/PV was quantified. Data represent two independent experiments (N=50-100 vacuoles per time point). Error bars indicate mean ± SD.

To establish this system in *T. gondii*, we focused on the dense granule secretory pathway. We selected the surface protein SAG1 lacking its GPI anchor as a representative cargo. Using this system, we demonstrate that the modified SAG1 cargo is efficiently retained in the ER when parasites are grown in biotin-free conditions. Upon biotin addition, the cargo exits the ER and is visible in the Golgi after 10 minutes. At approximately 20 minutes after biotin addition, cargo-containing puncta, presumably vesicles, are visible in the parasite cytosol. We further show that treatment with brefeldin A (BFA), an inhibitor of ER-to-Golgi trafficking, or depletion of the cis-Golgi-associated protein, *Toxoplasma* Golgi Integrity Factor (TGIF) (Pearce and Heaslip, 2026), impairs cargo exit from the ER. Together, these findings establish the RUSH system as a tool for monitoring synchronized secretory protein trafficking in *T. gondii* and demonstrate its utility for investigating trafficking defects following perturbations of the endomembrane system. Further applications of this system using microneme and rhoptry cargo will help elucidate the kinetics and compartment-specific requirements of their respective trafficking pathways.

## Results and Discussion

### The dense granule marker SAG1ΔGPI can be retained in the ER using the RUSH system

The RUSH system consists of two components: a compartment-localized streptavidin-based hook and a secretory cargo fused to a streptavidin-binding protein (SBP) and a fluorescent protein. To establish these components in *T. gondii*, we first expressed the cargo in a parasite line containing an inducible knockdown system for a cis-Golgi-associated protein TGIF (TGIF-iKD) (Pearce and Heaslip, 2026). For the cargo, we used surface antigen SAG1 lacking its GPI-anchor (SAG1ΔGPI), which traffics through the dense granule pathway (Heaslip et al., 2016). SAG1ΔGPI was fused to a neonFP and a SBP (SAG1ΔGPI-neonFP-SBP) and expressed from the dispensable *Ku80* locus under the control of the DHFR promoter. The cargo exhibited the expected localization in dense granules in the parasite cytosol (arrow) and in the PV upon secretion (arrowhead) (**Fig. 1B, Cargo**). In this parasite line, we then introduced the *hook*, streptavidin fused to a V5 epitope tag and the ER retention motif HDEL (Streptavidin-V5-HDEL) and expressed from the dispensable *UPRT* locus under the control of the strong α-tubulin promoter. This construct localized to the ER as evidence by colocalization with the ER marker tdtomato-HDEL (**Fig. 1B, Hook**).

Next, we investigated whether the cargo could be retained in the ER under biotin-free growth conditions. To generate biotin-free medium, biotin was depleted from fetal bovine serum using streptavidin-agarose resin (see Materials and Methods). Infections were performed on confluent HFF monolayers that was preconditioned in biotin-free medium for 12-24 h prior to parasite addition. Under these conditions, the cargo was predominantly localized to the ER, although varying levels of fluorescent signal were also observed within the parasitophorous vacuole (PV) (**Fig. 1C, −biotin**). This residual signal may be due to incomplete cargo retention, or secretion of pre-existing dense granules prior to cargo retention. If some of the secreted protein was due to incomplete retention, we reasoned that longer growth times in biotin-free conditions could reduce the level of protein in the PV, so parasites were grown in biotin-depleted media for an additional passage before imaging. However, prolonged growth in the absence of biotin slowed parasite growth and was not pursed further.

Next, we investigated the biotin concentration required for cargo release. Parasites were treated with three concentrations of biotin (0.25 mM, 1 mM, and 2.5 mM) and imaged at 10-minute intervals over a 60-minute period. Cargo localization was then quantified. Upon addition of 2.5mM biotin, cargo accumulated at the apical end of the nucleus, likely corresponding to the ER exit site (ERES) or Golgi in ∼10 minutes (**Fig. 1C, 10 min, Fig. 1D**). At later time points, fluorescent puncta appeared throughout the parasite cytosol, consistent with dense granules, followed by an apparent increase in fluorescence in the PV (**Fig. 1C, (+) biotin, 25 and 40 min, Fig. 1D**). A similar trafficking pathway was observed after treatment with 1mM and 0.25mM biotin, however release from the ER was delayed until ∼20 and 40 minutes after biotin addition, respectively (**Fig. 1D**). These observations demonstrated that biotin addition releases the retained cargo and allows visualization of its sequential movement through the secretory pathway. Additionally, the rate of ER release is dependent on biotin concentration. 2.5mM biotin was used in all subsequent experiments to achieve the rapid cargo release.

### Dense granule RUSH cargo sequentially colocalizes with secretory compartment markers following release from the ER

To establish the kinetics of RUSH cargo trafficking, we monitored cargo localization relative to three compartment markers that were transiently expressed in parasites. Tdtomato-HDEL was used as an ER marker, mGRASP-mCherry as a marker of the cis-Golgi (Pfluger et al., 2005), and GRA24-mCherry as a marker of dense granule vesicles and PV (Braun et al., 2013). Following transfection, parasites were cultured under biotin-depleted conditions for ∼15 hours, and images were taken before biotin addition and at 10-minute intervals following biotin addition to monitor cargo progression through the secretory pathway. At each time point, the colocalization between the cargo and each compartment marker was assessed using Pearsons’s correlation coefficient.

Prior to biotin addition the RUSH cargo (strongly colocalized with the ER marker (**Fig. 2A**), with a Pearson’s Correlation Coefficient (PCC) of 0.707±0.06 (mean±sd) (**Fig. 2B**). Line scans showing fluorescence intensity profiles further confirmed the strong overlap between cargo and ER signals. 20 minutes after biotin addition, there was a significant reduction in the PCC value to 0.416±0.05, which further decreased to 0.178±0.03 at the 30-minute time point (**Fig. 2B, Fig. S1A**). These data indicate that RUSH cargo is trafficked from the ER between 10 and 30 minutes following biotin addition.

**Figure 2:**
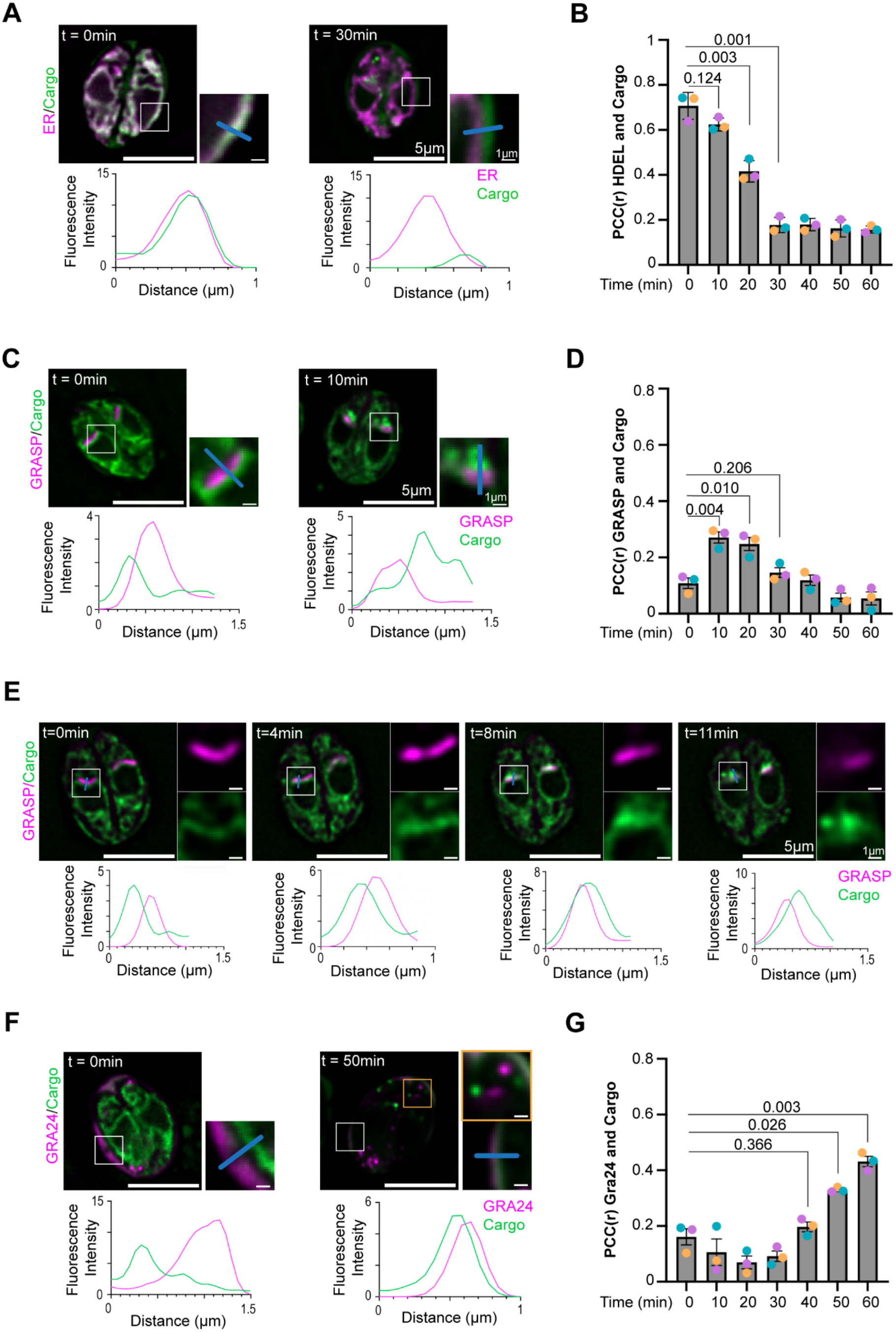
Selective release of dense granule cargo from the ER using the RUSH system. (A) Localization of RUSH cargo (green) and the ER marker tdTomato-HDEL (magenta) before (0 min) and 30 minutes after biotin addition. Images are representative of three independent experiments (N = 168 vacuoles). (B) Quantification of colocalization between RUSH cargo and HDEL using Pearson’s Correlation Coefficient (PCC) at 10-minute intervals from 0 to 60 minutes following biotin addition. (C) Localization of RUSH cargo (green) and the cis-Golgi marker mGRASP (magenta) before (0 min) and 10 minutes after biotin addition. Images are representative of three independent experiments (N = 206 vacuoles). (D) Quantification of colocalization between RUSH cargo and mGRASP using Pearson’s Correlation Coefficient (PCC) at 10-minute intervals from 0 to 60 minutes following biotin addition. (E) Time-lapse images of RUSH cargo (green) and mGRASP (magenta), with images acquired at 1-minute intervals for 15 minutes following biotin addition. Representative frames from 0-, 4-, 8-, and 11-minute time points are shown. Images are representative of five independent time-lapse recordings. (F) Localization of RUSH cargo (green) and the dense granule marker Gra24 (magenta) before (0 min) and 50 minutes after biotin addition. The orange inset shows that RUSH cargo and GRA24-positive vesicles do not colocalize. White inset shows colocalization in the PV. Images are representative of three independent experiments (N = 206 vacuoles). (G) Quantification of colocalization between RUSH cargo and GRA24 using PCC at 10-minute intervals from 0 to 60 minutes following biotin addition. In all panels, white boxes denote regions used for insets. Blue lines indicate regions used for fluorescence intensity line scans. Scale bars are as indicated. For panels B, D, and G, p values from paired Student’s t-test are indicated.

To monitor RUSH cargo trafficking following its release from the ER, we examined cargo localization relative to the cis-Golgi. Before biotin addition, RUSH cargo exhibited minimal colocalization with mGRASP, as expected (**Fig. 2C**), with a PCC of 0.18±0.03 (mean±sd) (**Fig. 2D**). Line scans indicate that Golgi is localized adjacent to the ER. Following biotin addition, colocalization increased, reaching peak levels at 10 and 20 min, with Pearson’s correlation coefficients (PCCs) of 0.27 ± 0.03 and 0.248 ± 0.04, respectively. Examination of the images and line-scan analyses revealed that the RUSH cargo accumulated predominantly adjacent to, rather than directly overlapping with, the cis-Golgi, likely accounting for the relatively modest PCC values. By 30 min, the PCC had decreased to 0.146 ± 0.03 (**Fig. 2D, S1B**). To further investigate the kinetics of RUSH cargo transit through the Golgi, we visualized RUSH cargo release using live cell imaging with a higher temporal resolution of 1 frame/minute (**Fig. 2E, Video 1**). This revealed strong but transient overlap between the RUSH cargo and mGRASP seven to eight minutes after biotin addition. Followed by accumulation of RUSH cargo adjacent to the cis-Golgi at later time points (**Fig. 2E**). These observations show that RUSH cargo rapidly traverses the cis-Golgi and before accumulating at what is likely the trans-Golgi network.

Finally, we examined colocalization between RUSH cargo and the dense granule protein, GRA24, to determine when cargo reached the PV (**Fig. 2F**). In the absence of biotin, colocalization between GRA24 and RUSH cargo was low, with a PCC of 0.145±0.05 (**Fig. 2F and G**). Fifty and sixty minutes after biotin addition, the PCC values between these markers was significantly increased to 0.330±0.009 and 0.432±0.03) (mean±sd) respectively (**Fig. 2G**). Line scans at the 50- and 60-minute time points confirmed substantial overlap between GRA24 and RUSH cargo fluorescence within the PV (**Fig. 2F, Fig. S1C**). Within the parasite, GRA24 and RUSH cargo containing vesicles only overlapped occasionally, with the majority of these proteins in different vesicle populations. This difference could be due to differences in the timing of expression of these Gra24 compared RUSH cargo which was expressed under the control of a constitutive promoter (**Fig. 2F**).

### Inhibiting ER to Golgi trafficking prevents RUSH cargo release

Next, we tested the utility of the RUSH system in accessing the consequence of protein disruption or drug treatment on endomembrane trafficking. First, we treated parasites with brefeldin A (BFA) which inhibits ARF1 activation by inhibiting its guanine nucleotide exchange factor. This disrupts formation of COPII coated vesicles at ER exit sites and inhibits of ER-to-Golgi trafficking (Bouchut et al., 2014; Cole and Proulx, 1975; Coppens et al., 1999; DeRocher et al., 2005). Parasites expressing the ER marker tdtomato-HDEL were treated with BFA for 1.5 hours and then imaged before and 60 minutes after biotin addition. In control parasites, RUSH cargo strongly colocalized with the ER marker before biotin addition and had a PCC value of 0.751±0.03 (mean±sd). 60 minutes after biotin addition RUSH cargo was visible in vesicles and in the PV. RUSH cargo colocalization with the ER was significantly reduced, with a PCC value of 0.273±0.05 (**Fig. 3A and C**). After BFA treatment, RUSH cargo was retained in the ER prior to biotin addition. However, 60 minutes after biotin addition, RUSH cargo remained in the ER, and the correlation coefficients were unchanged (PCC of 0.717±0.03 and a PCC of 0.766±0.02 before and 60 minutes after biotin addition respectively) (**Fig. 3A and C**).

**Figure 3:**
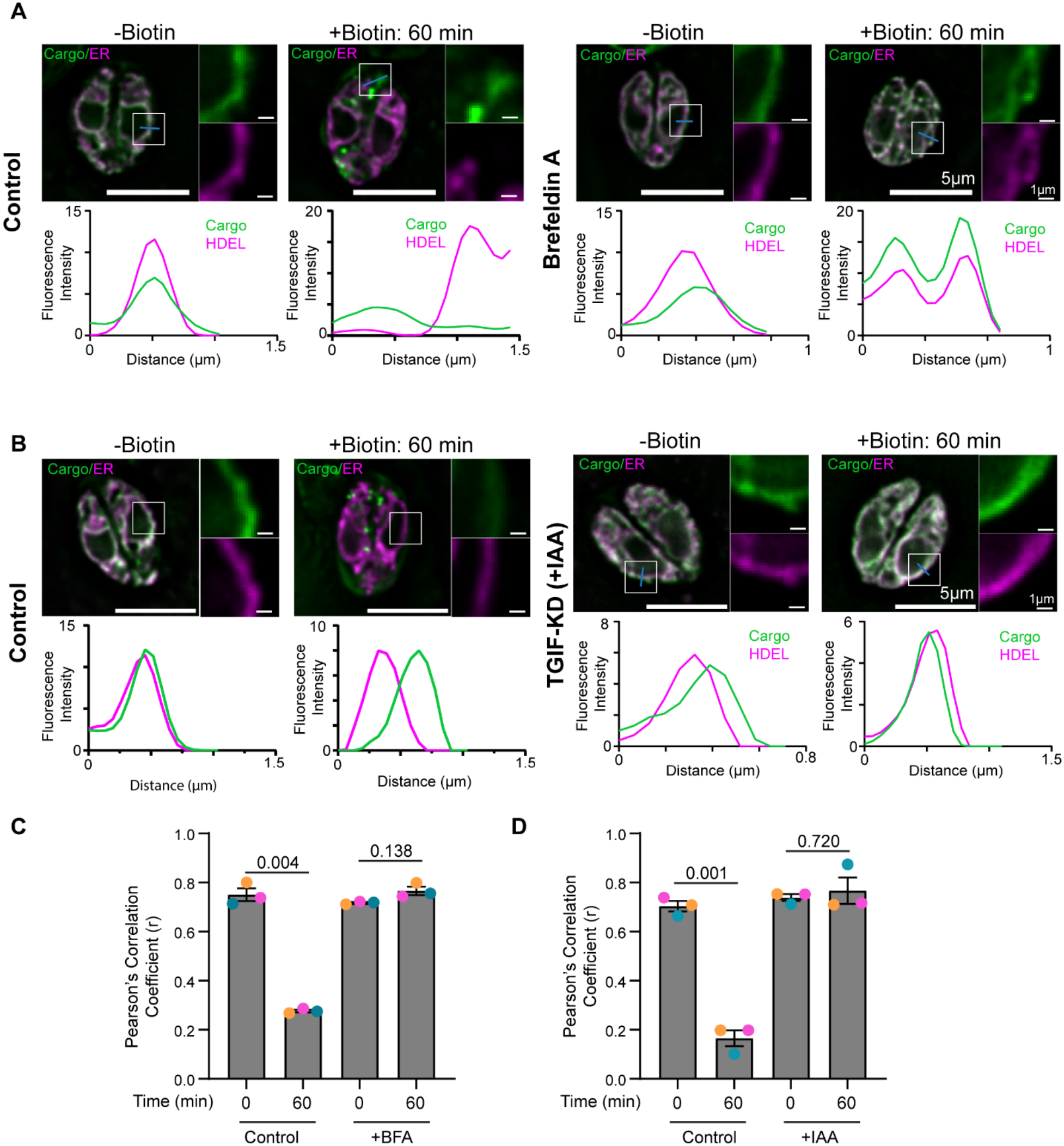
BFA treatment and TGIF knockdown prevent RUSH cargo release from the ER. (A) Localization of RUSH cargo (green) and ER marker (magenta) in parasites treated with DMSO (control) or BFA for 90 minutes before and 60 minutes after biotin addition. Images shown are representative of three independent experiments (N = 20 vacuoles per condition). (B) Localization of RUSH cargo (green) and ER marker (magenta) in parasites treated with ethanol (control) or IAA (TGIF-KD) before and 60 minutes after biotin addition. Images shown are representative of three independent experiments (N = 172 control vacuoles and 172 IAA-treated vacuoles). In panels A and B, white boxes denote regions used to make insets. Blue lines indicate regions used for fluorescence intensity line scans. Scale bars are as indicated. (C) Colocalization between RUSH cargo and tdTomato-HDEL measured using PCC before and 60 minutes after biotin addition in control cells and after BFA treatment. (D) Colocalization between RUSH cargo and tdTomato-HDEL measured using PCC before and 60 minutes after biotin addition in control cells and after TGIF knockdown (+IAA). Colored circles indicate mean values from three independent experiments. P-values from paired Student’s t-tests are indicated. Error bars represent standard error of the mean (SEM).

Next, we tested if loss of a Golgi-associated protein, TGIF, disrupted dense granule trafficking. We recently demonstrated that this protein is required for maintaining Golgi structure and is required for trafficking of microneme and rhoptry neck proteins (Pearce and Heaslip, 2026). TGIF protein levels were depleted using the auxin inducible degron (AID) system, so RUSH cargo movement was observed in parasites treated with ethanol (control) or IAA (TGIF knockdown) for 15 hours. In control parasites, RUSH cargo strongly colocalized with the ER marker tdTomato-HDEL and was efficiently released from the ER upon the addition of biotin, as expected (**Fig. 3B and C**). In contrast, in TGIF-depleted parasites the RUSH cargo and the ER marker exhibited strong colocalization both before and 60 minutes after biotin addition (PCC values of 0.739±0.03 and 0.722±0.06, respectively) (**Fig. 3B and C**). This result indicates that Golgi integrity is important for efficient trafficking through the dense granule secretory pathway.

This study demonstrates the utility of the RUSH system for illuminating dense granule trafficking pathways. We show that upon ER release, dense granule cargo rapidly traverses the cis-Golgi before accumulation in the TGN approximately 20 minutes after ER release. Subsequently, DG vesicles form in the cytosol and prior to secretion into the PV. This system can identify defects in secretory protein trafficking following both pharmacological and genetic perturbations of the endomembrane system. Although BFA treatment and TGIF depletion disrupt Golgi function through different mechanisms, both conditions resulted in persistent ER retention following biotin addition. Adapting this system in future studies to visualize microneme and rhoptry protein trafficking could reveal differences in their trafficking pathways and enable the characterization of signaling and cytoskeletal components necessary for protein trafficking.

## Materials and Methods

### Parasite culture and Transfection

*T. gondii* tachyzoites derived from the RH strain were used in all experiments. Parasites were maintained in human foreskin fibroblasts (HFFs) in Dulbecco’s Modified Eagle Media (DMEM) (ThermoFisher, Carlsbad CA) containing 1% (v/v) heat inactivated fetal bovine serum (FMS) (VWR, Radnor PA), 1X antibiotic/antimycotic (ThermoFisher), 1mM sodium pyruvate (Gibco Cat# 11360-070) as described in (Roos et al., 1994). Cells were grown at 37ºC, 5% CO_2_. All parasite transfections were completed as described in (Roos et al., 1995) using a BTX electroporator with the following settings: voltage 1500V, resistance 25Ω and capacitance 25μF. For transient transfection, 25μg of plasmid was transfected and parasites grown in confluent HFF monolayers on either MatTek dishes (MatTek corporation, Ashland MA) for live cell imaging or on coverslips before fixed cell imaging.

To generate biotin-depleted fetal bovine serum (FBS), 1 mL or 100 μL of streptavidin agarose resin (Sigma-Aldrich, Cat# 69203-3) was pelleted by centrifugation at 500 x g for 2 min for preparation of 10% or 1% serum-containing media, respectively. The resin was washed once with 400 μL of 1× PBS (Thermo Fisher Scientific, Cat# 18912-014) and resuspended in 10 mL or 1 mL FBS for the preparation of 10% or 1% DMEM, respectively. The resuspended resin was then added to an additional 40 mL FBS (for 10% DMEM) or 4 mL FBS (for 1% DMEM) and incubated overnight at 4°C with gentle agitation to deplete free biotin. Following incubation, the resin was removed by centrifugation at 300 xg for 5 min, and the supernatant was collected, filtered sterilized, and used to prepare DMEM as described above. Imaging medium consisted of FluoroBrite DMEM (Thermo Fisher Scientific, Cat# A19967) supplemented with 1% biotin-depleted FBS and 1× antibiotic-antimycotic solution.

#### Growth in biotin depleted media

HFFs were grown to confluence in growth media containing 10% FBS. 12-15 hours before addition of parasites, growth media was switched to biotin-free media with 1% FBS. Parasites were then added directly to HFFs in biotin-free media.

### Drug Treatments

#### Auxin/IAA

The RUSH system was established in TGIF-iKD parasites (Pearce and Heaslip, 2026). To induce degradation of TGIF using the AID system, parasites were treated for 15 hours with 25μM of 3-indoleacetic acid (IAA/auxin) (Sigma-Aldrich Catalog#: I2886) (Brown et al., 2018).

#### BFA treatment

To disrupt ER to Golgi trafficking parasites were grown overnight in MetTak dishes. Growth media was replaced with biotin-free fluorobrite DMEM (Gibco, Thermo Fisher Scientific, Carlsbad, CA, USA; Cat. No. 11965-092) containing 5μg/mL BFA (Sigma-Aldrich Catalog#: B7651) and incubated for 90 minutes before transfer to the microscope for imaging.

#### Biotin treatment

A 10 mM biotin stock solution was prepared by dissolving 2.44 mg of biotin in 10 mL of FluoroBrite imaging medium, followed by sterile filtration through a 0.2 μm membrane filter. Prior to imaging, biotin-depleted DMEM was replaced with 1.5 mL of biotin-depleted imaging medium and equilibrated at 37°C. Immediately before image acquisition, biotin was added directly to the imaging medium to achieve final concentrations of 2.5, 1, or 0.25 mM by adding 500 μL of 10, 4, or 1 mM biotin solution, respectively. The 4 and 1 mM biotin solutions were prepared by serial dilution of the 10 mM stock in FluoroBrite imaging medium. Time-zero images were acquired immediately before biotin addition.

### Parasite line creation

All primers and plasmids used in this study are listed in Table S1 and S2, respectfully.

#### Creation of the RUSH cargo and hook constructs

##### Cargo

The RUSH cargo construct, SAG1ΔGPI with a C-terminal NeonFP and SBP, was integrated into the Ku80 locus (Kellermeier and Heaslip, 2024). A plasmid was created containing the RUSH cargo flanked by the pDHFR (pmin) promoter and DHFR 3’UTR (**Fig. S2A**). To create a HR oligo for CRISPR-Cas9 editing of the Ku80 locus this expression cassette was amplified using primers 5px1 F and 5px2 R. 45μL of PCR product and 25μg of plasmid containing a guideRNA targeting the ΔKu80 locus (pU6_Ku80) (Kellermeier and Heaslip, 2024) were transfected into TGIF-Ty parasites. Parasites were grown for 48 hours until parasite egress and GFP positive parasites were isolated using Fluorescent Activated Cell sorting (FACS) into a 96-well plate (Corning Catalog#: 3585) containing a confluent monolayer of HFFs and grown for 8 days.

##### Hook

The hook construct, Streptavidin with C-terminal V5 and HDEL ER retention motifs, was integrated into the dispensable UPRT locus (Brown et al., 2018) (**Fig. S2B**). To create a HR oligo for CRISPR-Cas9 editing of the UPRT locus this expression cassette was amplified using primers UPRT F and R. 45μL of PCR product and 25μg of plasmid containing a guideRNA targeting the UPRT locus (pU6_UPRT, AddGene plasmid # 52694) were transfected into TGIF-Ty parasites. 24 hours after transfection growth media was replaced with media containing 10μM FUDR (Sigma Cat# F0503). Drug resistant parasites subcloned by limiting dilution to a 96-well plate containing a confluent monolayer of HFFs and grown for 8 days. Clones were screened for positives using immunofluorescence with an anti-V5 antibody as described below. A single clone was used for all experiments.

### Microscopy

Fluorescence microscopy images were obtained using a DeltaVision Elite microscope system with an Olympus base with a 100 × 1.39 NA and 60 × 1.42 NA objective. This microscope has an environmental chamber heated to 37ºC. This system is equipped with a scientific CMOS camera and DV Insight solid-state illumination module with the excitation wavelengths: DAPI = 390/18 nm, FITC = 475/28 nm, TRITC = 542/27 nm, and Alexa 647 = 632/22 nm). Single band pass emission filters had wavelengths: DAPI = 435/48 nm, FITC = 525/48 nm, TRITC = 597/45 nm, and Alexa 647 = 679/34 nm. A Z-step of 0.02μm was used to obtain multiple focal planes for fixed imaging. Fluorescent images used in figures are represented as a maximum intensity projection of Z-stacks of deconvolved images Brightness and contrast for all fluorescent images were adjusted for print. All adjustments were normalized within each data set.

Images were deconvolved using SoftWoRx v7.2.2 (Conservative ratio, 10 iterations). Brightness and contrast of images was adjusted linearly for print. Images, including measurements and processing, were analyzed in ImageJ2 v2.2.0/1.53t.

#### Anti-V5 immunofluorescence assay

Parasites were fixed with 4% paraformaldehyde (PFA) (Electron microscopy sciences, Hatfield PA, Cat# 15714) in 1xPBS (ThermoFisher, Cat# 18912-014) for 15 minutes at room temperature (RT). Parasites were washed 3x in 1xPBS and permeabilized in 0.25% TX-100 (ThermoFisher Cat# 28314) in 1xPBS for 15 minutes at RT. Parasites were washed 3x in 1xPBS and blocked in 2% BSA (ThermoFisher Cat# BP9703-100) for 15 minutes at RT before being washed 3x in 1xPBS. Parasites were incubated in anti-V5 antibody (Chromotek: SV5-P-K) diluted 1:500 in 1xPBS-2%BSA for 30 minutes, washed 3x in 1xPBS and incubated with goat anti-mouse AlexaFluor 546 secondary antibody (Invitrogen: A11030). Cells were wash three times in 1xPBS and slides mounted on slides using either Prolong Gold anti-fade (ThermoFisher, Catalog# P36930) or Prolong Diamond anti-fade reagent (ThermoFisher, Catalog# P36965). Clear nail polish was added to the edges of the coverslips and dried overnight before imaging.

#### Pearsons Correlation Analysis

Three organelle markers were used to define trafficking through the secretory pathway: tdTomato-HDEL for the endoplasmic reticulum (ER), mGRASP-mCherry for the cis-Golgi, and GRA24-mCherry for dense granules. Marker plasmids were transiently transfected into the TGIF-Ty-RUSH parasite line, and parasites were cultured in biotin-depleted DMEM for 15 h prior to imaging. Across three independent experiments, a total of 168 vacuoles expressing the ER marker, 206 vacuoles expressing the Golgi marker, and 206 vacuoles expressing GRA24-mCherry were imaged and analyzed. Images were deconvolved and colocalization between the RUSH cargo and each organelle marker was quantified using Pearson’s correlation coefficient (PCC) in ImageJ with the Coloc2 plugin. PCC values range from −1 to 1, where 0 indicates no linear correlation, positive values indicate increasing colocalization, and values approaching 1 indicate a strong positive correlation between the fluorescence signals. To test if BFA treatment affected RUSH cargo trafficking, colocalization analysis was performed to compare the colocalization of tdTomato-HDEL with RUSH cargo in control parasites, after BFA treatment or TGIF knockdown both before and 60 minutes after biotin treatment. 95 control and 90 BFA treated vacuoles were analyzed over three independent experiments. In TGIF knockdown experiments, 172 control vacuoles and 172 IAA treated vacuoles were imaged across three independent experiments. Images were deconvolved using SoftWoRx v7.2.2 (Conservative ratio, 10 iterations). Image processing was preformed using ImageJ2 v2.2.0/1.53t. Student t-tests statistical analysis was done using Prism GraphPad v10.6.1. Graphs were generated in Prism GraphPad v10.6.1.

## Acknowledgements

We would like to thank members of the Heaslip Lab for helpful discussions during these experiments.

## Author Contributions Statement

CSP, MBG and ATH designed the experiments. CSP and MBG conducted the experiments. All authors analyzed the data and co-wrote the paper.

## Competing Interests Statement

The authors declare no competing interests.

## Funding

This work was supported by the National Institutes of General Medical Science R35GM138316 awarded to A.T.H.

## Notes

### Competing Interest Statement

The authors have declared no competing interest.

