## Supplemental Figures and Tables for "Retention Using Selective Hooks (RUSH) reveals dense granule trafficking dynamics in *Toxoplasma gondii*"

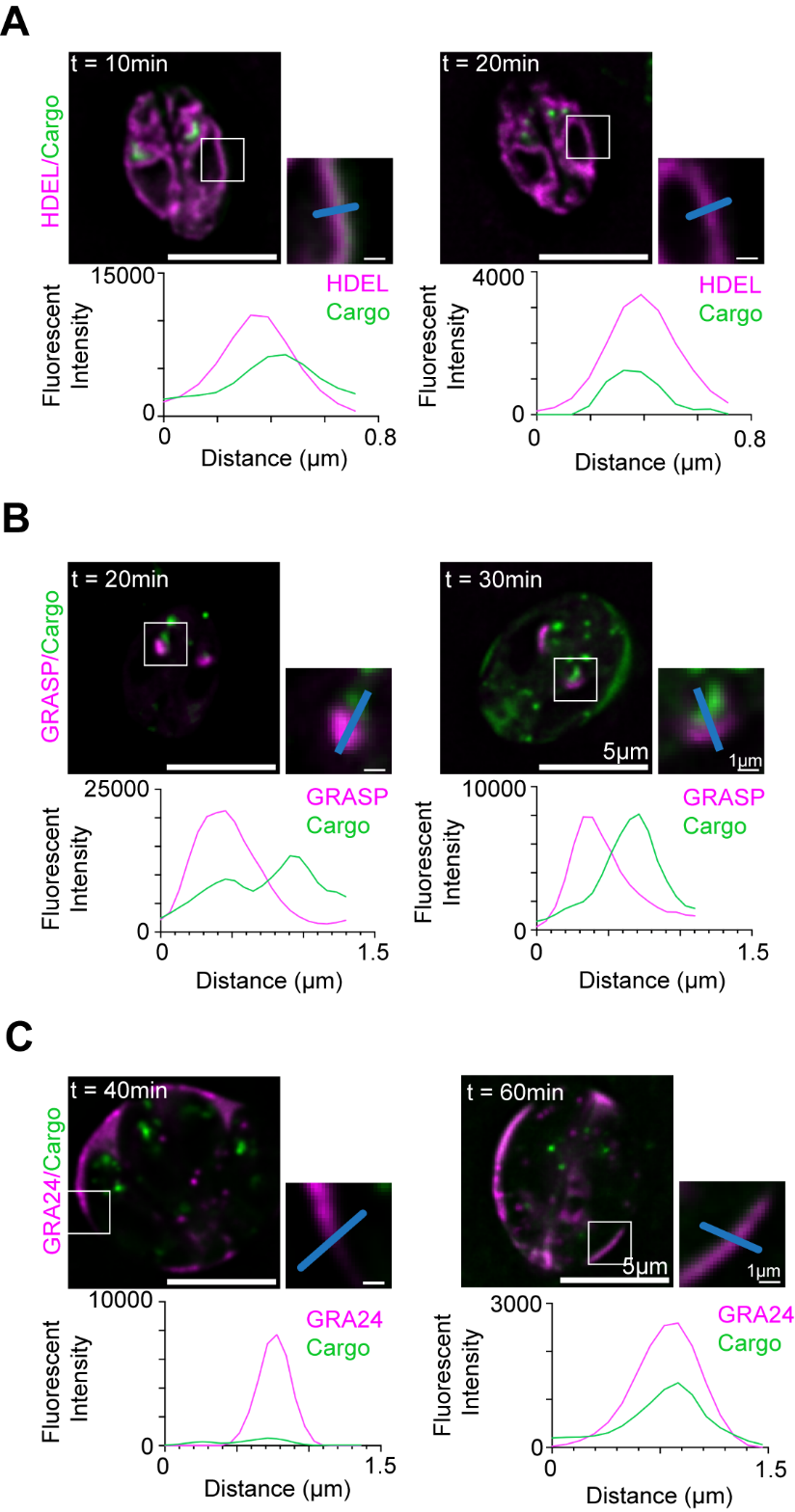

**Figure S1.** (A) Fluorescence images showing RUSH cargo (green) with (A) HDEL, (B) mGrasp and (C) Gra24 (magenta) at times as indicated after biotin addition. White boxes indicate regions enlarged in the insets with blue lines indicating region used to make fluorescence intensity line scans. Scale bars are 5µm in the main panels, 1µm in the insets. Images are representative of three independent experiments, N = 168 vacuoles in (A), N = 206 vacuoles in (B), and N= 206 vacuoles in (C).

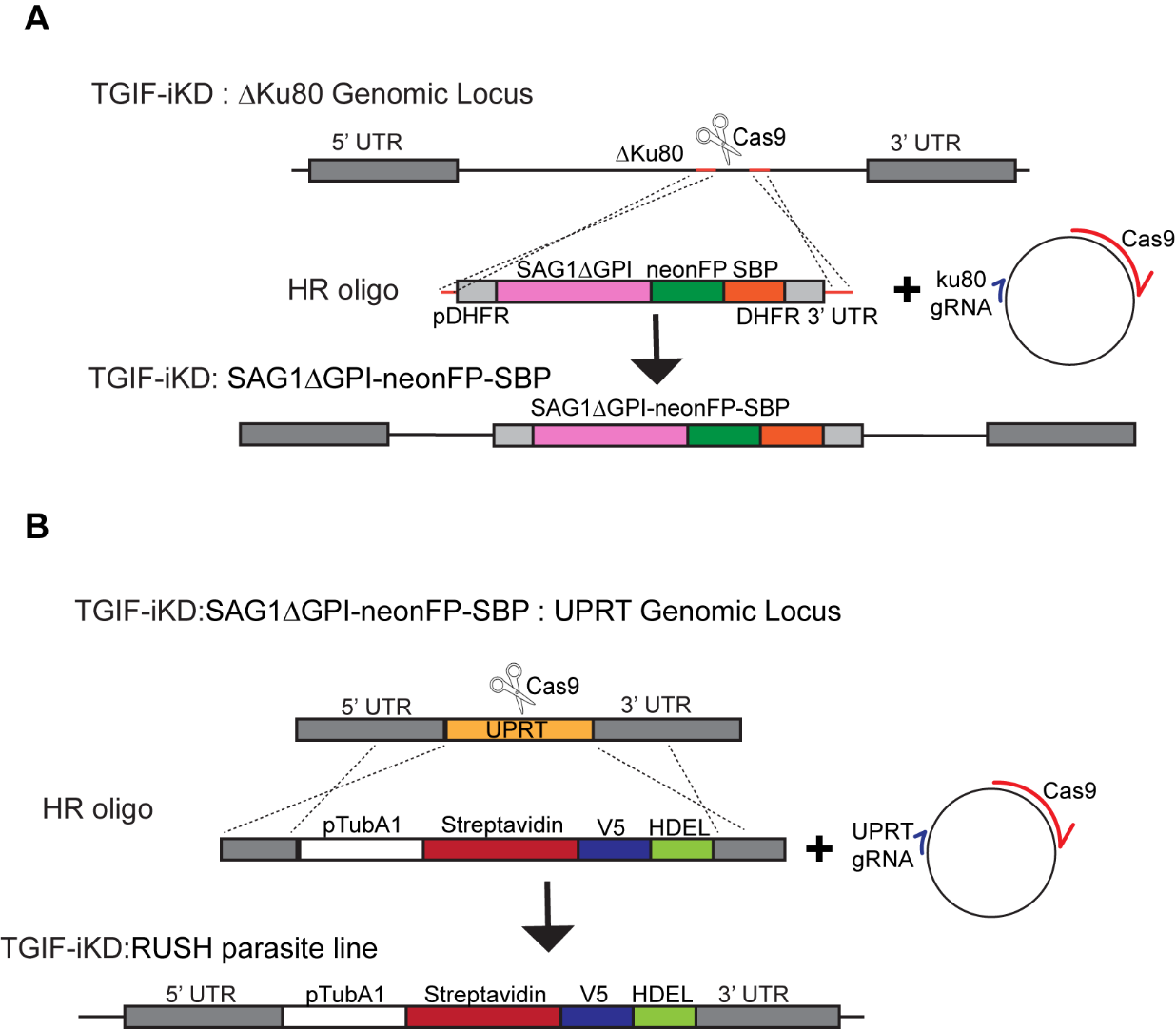

**Figure S2**. (A) Schematic showing the creation of TGIF-iKD: SAG1∆GPI-neonFP-SBP. The SAG1∆GPI-neonFP-SBP expression cassette is driven by the DHFR promoter was inserted into the Ku80 genomic locus. (B) Schematic showing the creation of the TGIF-iKD: RUSH parasite line. The Streptavidin-V5-HDEL expression cassette was inserted into the UPRT locus driven by the alpha-tubulin promoter. The sequences of plasmids used as templates for HR oligo synthesis as listed in Table S2.

**Video Legend**

**Video S1 – Time lapse video of cargo transit through the Golgi**

Representative time-lapse fluorescence microscopy of RUSH parasites expressing GRASP-mCherry as a Golgi marker. Images were acquired at a rate of 1 frame/minute for 15 minutes to visualize the relative localization of RUSH cargo (green) and the Golgi (magenta) in live parasites. Playback is 240x real time. Scale bar is 5µm.

**Supplementary Tables**

| **Primer** | **Direction** | **Sequence** | **Use** |
| --- | --- | --- | --- |
| 5px1 | F | actcgttggacacgccgcgtgtaatagagggccggCC CTACCGTCGACGGTATCGATAAG | pu6 Ku80 HR Oligo |
| 5px2 | R | gatggacgaaactggaagtcgaaagggaaccCCAA CGCGTGCGCAGAAAC | pu6 Ku80 HR Oligo |
| UPRT F | F | CTTTCCGTTATCCCTTCTGTC | pu6 UPRT HR Oligo |
| UPRT R | R | CTTTTTTTCTGTGTTCCTGCC | pu6 UPRT HR Oligo |
| Ku80 gRNA |  | gGCCGGACGTCCTTTCTCAG |  |
| UPRT gRNA |  | GGCGTCTCGATTGTGAGGGC |  |

**Table S1** – Primers used in this study

**Cargo: SAG1ΔGPI-Neon-SBP**

AAGCGGAAGAGCGCCCAATACGCAAACCGCCTCTCCCCGCGCGTTGGCCGATTCATTAATGCAGCTGGCACGACAGGTTTCCCGACTGGAAAGCGGGCAGTGAGCGCAACGCAATTAATGTGAGTTAGCTCACTCATTAGGCACCCCAGGCTTTACACTTTATGCTTCCGGCTCGTATGTTGTGTGGAATTGTGAGCGGATAACAATTTCACACAGGAAACAGCTATGACCATGATTACGCCAAGCTCGGAATTAACCCTCACTAAAGGGAACAAAAGCTGGTACCGGGCCCCTACCGTTCGTATAGCATACATTATACGAAGTTATGAATTCCTGCAGCCCCCGAGACGCGTGTTCTAACCACAAACCTTGAGACGCGTGTTCCAACCACGCACCCTGACACGCGTGTTCCAACCACGCACCCTGAGACGCGTGTTCTAACCACGCACCCTGAGACGCGTGTTCTAACCACGCACCCTGAGACGCGTGTTCTGCCGCACAATGTGCACCTGTAGGAAGCTGTAGTCACTGCTGATTCTCACTGTTCTCGGCAAGGGCCGACGACCGGAGTACAGTTTTTGTGGGCAGAGCCGTTGTGCAGCTTTCCGTTCTTCTCGGTTGTGTCACATGTGTCATTGTCGTGTAAACACACGGTTGTATGTCGGTTTCGCTGCACCACTTCATTATTTCTTCTGGTTTTTTGACGAGTATGCATGAGAAAAAAATCACTGGATATACCACCGTTGATATATCCCAATGGCATCGTAAAGAACATTTTGAGGCATTTCAGTCAGTTGCTCAATGTACCTATAACCAGACCGTTCAGCTGGATATTACGGCCTTTTTAAAGACCGTAAAGAAAAATAAGCACAAGTTTTATCCGGCCTTTATTCACATTCTTGCCCGCCTGATGAATGCTCATCCGGAATTCCGTATGGCAATGAAAGACGGTGAGCTGGTGATATGGGATAGTGTTCACCCTTGTTACACCGTTTTCCATGAGCAAACTGAAACGTTTTCATCGCTCTGGAGTGAATACCACGACGATTTCCGGCAGTTTCTACACATATATTCGCAAGATGTGGCGTGTTACGGTGAAAACCTGGCCTATTTCCCTAAAGGGTTTATTGAGAATATGTTTTTCGTCTCAGCCAATCCCTGGGTGAGTTTCACCAGTTTTGATTTAAACGTGGCCAATATGGACAACTTCTTCGCCCCCGTTTTCACCATGGGCAAATATTATACGCAAGGCGACAAGGTGCTGATGCCGCTGGCGATTCAGGTTCATCATGCCGTTTGTGATGGCTTCCATGTCGGCAGAATGCTTAATGAATTACAACAGTACTGCGATGAGTGGCAGGGCGGGGCTTAATTAATCACCGTTGTGCTCACTTCTCAAATCGACAAAGGAAACACACTTCGTGCAGCATGTGCCCCATTATAAAGAAACTGAGTTGTTCCGTTGTGGCTTGCAGGTGTCACATCCACAAAAACCGGCCGACTCTAAATAGGAGTGTTTCGCAGCAAGCAGCGAAAGTTTATGACTGGGTCCGAATCTCTGAACGGATGTGTGGCGGACCTGGCTGATGTTGATCGCCGTCGACACACGCGCCACATGGGTCAATACACAAGACAGCTATCAGTTGTTTTAGTCGAACCGGTTAACACAATTCTTGCCCCCCCGAATAACTTCGTATAGCATACATTATACGAACGGTATCGACGGTATCGATAAGCTTGATCAGCACGAAACCTTGCATTCAAACCCGCCCGCGGAAGATCCGATCTTGCTGCTGTTCGCAGTCCCAGTAGCGTCCTGTCGGCCGCGCCGTCTCTGTTGGTGGGCAGCCGCTACACCTGTTATCTGACTGCCGTGCGCGAAAATGACGCCATTTTTGGGAAAATCGGGGAACTTCATTCTTTAAAAGTATGCGGAGGTTTCCTTTTTCTTCTGTTCGTTTCTTTTTCTCGGGTTTGATAACCGTGTTCGATGTAAGCACTTTCCGTCTCTCCTCCGTGCTTTGTTCGACATCGAGACCAGGTGTGCAGATCCTTCGCTTGTCGATCCGGAGACGCGTGTCTCGTAGAACCTTTTCATTTTACCACACGGCAGTGCGGAGCACTGCTCTGAGTGCAGCAGGGACGGGTGAAGTTTCGCTTTAGTAGTGCGTTTCTGCTCTACGGGGCGTTGTCAGATCCGCTAGCATGTTTCCGAAGGCAGTGAGACGCGCCGTCACGGCAGGGGTGTTTGCCGCGCCCACACTGATGTCGTTCTTGCGATGTGGCGTTATGGCATCGGATCCCCCTCTTGTTGCCAATCAAGTTGTCACCTGCCCAGATAAAAAATCGACAGCCGCGGTCATTCTCACACCGACGGAGAACCACTTCACTCTCAAGTGCCCTAAAACAGCGCTCACAGAGCCTCCCACTCTTGCGTACTCACCCAACAGGCAAATCTGCCCAGCGGGTACTACAAGTAGCTGTACATCAAAGGCTGTAACATTGAGCTCCTTGATTCCTGAAGCAGAAGATAGCTGGTGGACGGGGGATTCTGCTAGTCTCGACACGGCAGGCATCAAACTCACAGTTCCAATCGAGAAGTTCCCCGTGACAACGCAGACGTTTGTGGTCGGTTGCATCAAGGGAGACGACGCACAGAGTTGTATGGTCACGGTGACAGTACAAGCCAGAGCCTCATCGGTCGTCAATAATGTCGCAAGGTGCTCCTACGGTGCAGACAGCACTCTTGGTCCTGTCAAGTTGTCTGCGGAAGGACCCACTACAATGACCCTCGTGTGCGGGAAAGATGGAGTCAAAGTTCCTCAAGACAACAATCAGTACTGTTCCGGGACGACGCTGACTGGTTGCAACGAGAAATCGTTCAAAGATATTTTGCCAAAATTAACTGAGAACCCGTGGCAGGGTAACGCTTCGAGTGATAAGGGTGCCACGCTAACGATCAAGAAGGAAGCATTTCCAGCCGAGTCAAAAAGCGTCATTATTGGATGCACAGGGGGATCGCCTGAGAAGCATCACTGTACCGTGAAACTGGAGTTTGCCGGGGCTAGATCTGTCTCGAAAGGTGAGGAAGACAATATGGCCAGCTTGCCAGCAACGCACGAGCTTCATATATTTGGGTCGATCAACGGTGTGGATTTCGACATGGTGGGTCAAGGCACAGGTAATCCTAATGACGGGTATGAAGAACTCAATTTGAAGAGCACTAAGGGAGATCTCCAGTTTTCCCCGTGGATTCTTGTGCCGCATATTGGTTATGGTTTTCATCAGTACTTACCATACCCCGATGGAATGTCGCCCTTCCAAGCAGCTATGGTGGACGGCTCGGGGTATCAAGTACATCGCACCATGCAATTTGAGGACGGAGCATCCCTCACCGTAAACTACCGCTATACGTATGAGGGGAGCCACATAAAAGGTGAGGCTCAAGTTAAAGGCACAGGCTTCCCAGCTGACGGCCCGGTCATGACCAATTCATTAACCGCTGCTGATTGGTGCCGTTCTAAGAAGACCTACCCTAACGACAAGACGATCATTAGTACTTTTAAGTGGAGTTATACCACAGGAAACGGAAAGCGGTATCGAAGCACTGCTCGAACAACCTACACATTTGCGAAGCCAATGGCCGCGAACTACTTGAAGAACCAGCCAATGTATGTGTTTCGAAAAACGGAACTGAAGCATTCGAAAACCGAGCTTAATTTTAAAGAGTGGCAGAAGGCGTTTACAGACGTGATGGGGATGGACGAATTGTATAAGCCTAGGATGGACGAGAAGACCACTGGTTGGCGAGGTGGACACGTTGTTGAAGGACTGGCTGGGGAACTTGAACAACTTCGTGCACGACTGGAGCATCACCCACAAGGTCAACGTGAACCATAACTTAAGTAATAAACAGAAGCTGCCCGTCTCTCGTTTTCCTCTCTTTTCGGAGGGATCAGGGAGAGTGCCTCGGGTCGGAGAGAGCTGACGAGGGGGTGCCAGAGACCCCTGTGTCCTTTATCGAAGAAAAGGGATGACTCTTCATGTGGCATTTCACACAGTCTCACCTCGCCTTGTTTTCTTTTTGTCAATCAGAACGAAAGCGAGTTGCGGGTGACGCAGATGTGCGTGTATCCACTCGTGAATGCGTTATCGTTCTGTATGCCGCTAGAGTGCTGGACTGTTGCTGTCTGCCCACGACAGCAGACAACTTTCCTTCTATGCACTTGCAGGATGGTGCAGCGCAAACGACGGAGAGAAAGGAGCACCCTCTCAGTTTCCCTACGATGTGCTGTCAGTTTCGACTCTTCACCGCGAACGATTGGCGATACGTCTCTGTTGACTTGTTAGGCTCCGACCACGAAGCTCCCTTAACTAGATAAGCCGCGACACCTAAGTGTACACCATTTGCAGATCGATAATCTGCGACCGCTGAATCCGTCCAGATCAGTAAAACCGCACCACCTAAGTGTAAACCTTGTTTAGGTCGATAAAATGCTACCAACCCCCACCCACAATCGAGCCTTGAGCGTTTCTGCGCACGCGTTGGCCTACGTGACTTGCTGATGCCTGCCTCTGGCCATTCATGCCAGTCAGTGCGCATAAAAATGTGGACACGGTCGGTTGACAAGTGTTCTGGCAGGCTACAGTGACACCGCGGTGGAGGGGGATCCACTAGTTCTAGAGCGGCCGCCACCGCGGTGGAGCTCCAATTCGCCCTATAGTGAGTCGTATTACAATTCACTGGCCGTCGTTTTACAACGTCGTGACTGGGAAAACCCTGGCGTTACCCAACTTAATCGCCTTGCAGCACATCCCCCTTTCGCCAGCTGGCGTAATAGCGAAGAGGCCCGCACCGATCGCCCTTCCCAACAGTTGCGCAGCCTGAATGGCGAATGGGACGCGCCCTGTAGCGGCGCATTAAGCGCGGCGGGTGTGGTGGTTACGCGCAGCGTGACCGCTACACTTGCCAGCGCCCTAGCGCCCGCTCCTTTCGCTTTCTTCCCTTCCTTTCTCGCCACGTTCGCCGGCTTTCCCCGTCAAGCTCTAAATCGGGGGCTCCCTTTAGGGTTCCGATTTAGTGCTTTACGGCACCTCGACCCCAAAAAACTTGATTAGGGTGATGGTTCACGTAGTGGGCCATCGCCCTGATAGACGGTTTTTCGCCCTTTGACGTTGGAGTCCACGTTCTTTAATAGTGGACTCTTGTTCCAAACTGGAACAACACTCAACCCTATCTCGGTCTATTCTTTTGATTTATAAGGGATTTTGCCGATTTCGGCCTATTGGTTAAAAAATGAGCTGATTTAACAAAAATTTAACGCGAATTTTAACAAAATATTAACGCTTACAATTTAGGTGGCACTTTTCGGGGAAATGTGCGCGGAACCCCTATTTGTTTATTTTTCTAAATACATTCAAATATGTATCCGCTCATGAGACAATAACCCTGATAAATGCTTCAATAATATTGAAAAAGGAAGAGTATGAGTATTCAACATTTCCGTGTCGCCCTTATTCCCTTTTTTGCGGCATTTTGCCTTCCTGTTTTTGCTCACCCAGAAACGCTGGTGAAAGTAAAAGATGCTGAAGATCAGTTGGGTGCACGAGTGGGTTACATCGAACTGGATCTCAACAGCGGTAAGATCCTTGAGAGTTTTCGCCCCGAAGAACGTTTTCCAATGATGAGCACTTTTAAAGTTCTGCTATGTGGCGCGGTATTATCCCGTATTGACGCCGGGCAAGAGCAACTCGGTCGCCGCATACACTATTCTCAGAATGACTTGGTTGAGTACTCACCAGTCACAGAAAAGCATCTTACGGATGGCATGACAGTAAGAGAATTATGCAGTGCTGCCATAACCATGAGTGATAACACTGCGGCCAACTTACTTCTGACAACGATCGGAGGACCGAAGGAGCTAACCGCTTTTTTGCACAACATGGGGGATCATGTAACTCGCCTTGATCGTTGGGAACCGGAGCTGAATGAAGCCATACCAAACGACGAGCGTGACACCACGATGCCTGTAGCAATGGCAACAACGTTGCGCAAACTATTAACTGGCGAACTACTTACTCTAGCTTCCCGGCAACAATTAATAGACTGGATGGAGGCGGATAAAGTTGCAGGACCACTTCTGCGCTCGGCCCTTCCGGCTGGCTGGTTTATTGCTGATAAATCTGGAGCCGGTGAGCGTGGGTCTCGCGGTATCATTGCAGCACTGGGGCCAGATGGTAAGCCCTCCCGTATCGTAGTTATCTACACGACGGGGAGTCAGGCAACTATGGATGAACGAAATAGACAGATCGCTGAGATAGGTGCCTCACTGATTAAGCATTGGTAACTGTCAGACCAAGTTTACTCATATATACTTTAGATTGATTTAAAACTTCATTTTTAATTTAAAAGGATCTAGGTGAAGATCCTTTTTGATAATCTCATGACCAAAATCCCTTAACGTGAGTTTTCGTTCCACTGAGCGTCAGACCCCGTAGAAAAGATCAAAGGATCTTCTTGAGATCCTTTTTTTCTGCGCGTAATCTGCTGCTTGCAAACAAAAAAACCACCGCTACCAGCGGTGGTTTGTTTGCCGGATCAAGAGCTACCAACTCTTTTTCCGAAGGTAACTGGCTTCAGCAGAGCGCAGATACCAAATACTGTTCTTCTAGTGTAGCCGTAGTTAGGCCACCACTTCAAGAACTCTGTAGCACCGCCTACATACCTCGCTCTGCTAATCCTGTTACCAGTGGCTGCTGCCAGTGGCGATAAGTCGTGTCTTACCGGGTTGGACTCAAGACGATAGTTACCGGATAAGGCGCAGCGGTCGGGCTGAACGGGGGGTTCGTGCACACAGCCCAGCTTGGAGCGAACGACCTACACCGAACTGAGATACCTACAGCGTGAGCTATGAGAAAGCGCCACGCTTCCCGAAGGGAGAAAGGCGGACAGGTATCCGGTAAGCGGCAGGGTCGGAACAGGAGAGCGCACGAGGGAGCTTCCAGGGGGAAACGCCTGGTATCTTTATAGTCCTGTCGGGTTTCGCCACCTCTGACTTGAGCGTCGATTTTTGTGATGCTCGTCAGGGGGGCGGAGCCTATGGAAAAACGCCAGCAACGCGGCCTTTTTACGGTTCCTGGCCTTTTGCTGGCCTTTTGCTCACATGTTCTTTCCTGCGTTATCCCCTGATTCTGTGGATAACCGTATTACCGCCTTTGAGTGAGCTGATACCGCTCGCCGCAGCCGAACGACCGAGCGCAGCGAGTCAGTGAGCGAGG

**Hook: Streptavidin-V5-HDEL**

GGTTGATTCGAGCAACTTACAAGGACAAGGCAATTAACCATCTTGCTATTTTTCCTGTTTTCGTCGTCATCGGCTGTCCTAGCTCTCACGGCTACCCATCGTTTTCCCAAGCGCTGTCAAGTGATGCCATTGGTTACACTGGACAAAGGCCCTGCAAATACGCGTGCCTCCATCATCGATCCCCCTTTATCTACTTTCTCGCTTTCCGTTATCCCTTCTGTCTGCTTTTTCCTTTCTCGGCTCCACCTCATTCCCCTCGTTCCTTGTAGCGGCCCCGGCTTCTACGTTCCGCCTGCGATTCCCGTATTGGTCACGCATCCACAAGGCGTATTCCTTTTTTCGTCGGACCTTTCCACAGGGCCTAGGCAGCATCATCTCTGGAAGCATCCCCTGAACTGCCTGAGTCTACCAAGAGCACTGGCGAAGGCTGTGAGTAGTCGGACAGGCACGGTGACTCATGTTGTTGGACAGTAGCGAGCTCTGGGTTAACCGCATATTCACTAACTGGCTCCGTCCTGTTGTCATTAGATACTGAATCAGGTAACGATACATGAGCAGCATCCTCGTGTTCCAGGCGCATGTCCTGCTCCGGCTTGCAACCAAGGACCCGTGGTTCATCTTTGGGTCTCTCCGTACTGGGTGGTAGAGGTGAAACTGTCGACGTGGATGCAGCTGCCCTGCTTAGAGTACGGACGAAGTGAATAGCTGCGTCTGCATGAACAAGGGGCTCTGAGGCCCGCTGTGATACGAAAGGTTTGCTGGCTACTGAACATAGGTCTCGCAGTGCGGGGGCATACTCCAGTCGGCCTTCACGAAACTTCGTGACCAGGCGATCAACAAGCGGCGTCACGCGAGTTAAATCCGTCCAGAGAAAGCCACCATAGTGCACCATATACTGCCGGCACATCTTGCTGAAAGTCGTGGCGTGTCGATCAGCTAAGTCCTGTGTGTACTTGGAAGTGAGCAGCTCTTCCAGTTCGGTCCAGTCATATTGCCATGCCCTAGCCACCGTTTCACCAGCGTCCGATGCAGGCTCACCTAGCCGATACCTGTGACCGTTCATATATGAGTTGCTATTACATCTGTCGGCCGTAACGACACAAGGAGATGCGGCTGGAGGCAACGGGTTTGTGAGCACCATTTTGACTCTGTCACGGAGTAAAAAACATTTATTCGAACTTTGTACGAGCGCAGTCAGTAGAAGTCAACCACGCGTATCAACTACGCTGCAATTACAGAGGACAGGGACAGGGAAAAAAAGCCGAAGAGGTTGCCGGTGTTAGGAGATGACGAGACGTTTAAACGGCCGCTGGCTATTGTTCGGGCATCGTTGAGCCACAAGCGATCAAGGTGAAAACAAAGTTAAATAGTTATGCTGGAGCGATTGCCCTGCTGAATCTTCAGATCGGACGAACAGTCATTCTGGCCCACTGTACTTGATGTGTTCGATGTAAATCACACTCAGTCGCGTGCTCGGTAGCAATCAAGTTGCTCTTTTCTCTCCTTTCTAGACACGGTAAGAACGCTTATGAACACGCATACACGCATAGTTTTTGCTAGAATGCAGCGACCAGATGTCGCAAGGTCGTCTCCCCCATCGACTGGAGAATCAAGAAAAACCTGCGTTGATCCCAAACGTACTCTGTGGTTGGTGCAACCAGAAGTTTCATACTGATCAAAAGCCAGTGAACAGCTGGGGGACATTGCAGGTCTGGTGCTTCAAGAAGCCTGAAGAAGAAAGTGGCGAAACCCTCGGCAGTTGCCTTGGAAGAGGCGCCGTGCATGTAACTTCTGAAGTGCGTAGTACCTGGCTCCTAATGCTGTTTTGTGTTTCGCTGTCTGGGCAGCAGTAGAATGCTGTGCCAGAATTAGCCACTATTTTAGACATTTATTTACACATTTTTTTTCTGATGAACTTGGCTTATTCATTTTTTCAAGTCTTGCCACTGGGTGGTGGCATGAGACTCGCTTAGATGTATGTGGGTGTTGCAATCACGCTGGATGCTCGGCTTATTTCTGAGTTTTTTGTGGTTTTGACAATGGGAACGATTTCAGAGCTACTATTTCACGTGGTACGGTTATGAGCCACTAAAAAAACGAAGAAAAACGCTGTTTGCAGAAACAATAGCAAACTGTTTTTCGTCATAGTAACTCAGCGCCCCCTTGCCCCCCCCCAGCAGTGAGATGCAAGACAATCCTCTCTACCACAGCTTTTGTTGCGTCTGTTTCAAATTTTCAGCGCTCGCGAAAGGCATCACGAACAACATTATGAGAGGGAGCAGGTTTGTGGGGCTGGCGGGTGCAGGAATGTGTTCCTGCGAAAAAGGCCTCTGCTGAGAAGGTCGTGGCGTTTGAAAAATATCCGAGGTAGCAAAGACTTGTTTCAGTGCTCCCCTTTTGAAGACCTGCGGCGGCAGTGCACTGAAGAGTAACTCCAAATCACCGCGGTGAGACTTGGTTTTTTCCGTTATCCTTCAGAAGAGTGTGTTTTCGTTTAATTCGTCACAGACCACGAAAAACGAACCATCGAAGACGATCACTGCGTCCGCGTGCATCTGGATGGATGACCCACATCTGTTGCAGCCGTCGCAGACATGCATGTCCCGCGTTCGTGAAATTCTCTGCATCAGCGGAGTGATCAGGAATCATCGTCTCAGCGGGATGACGTTGCGGAGCAGGCCGGCTCGCGGTGGGCAGTCAGATGCCGAAGGCGTAACTCAGGACGGCTTGCGCTCATCGCAGAACAGGGGTGGTGCCTGCATTGGGTGCGGTTGGTGATCCTGGTTGGACCGGTGGAGATGCGCGCGCACGAAGGGGATGTGTCAGAAACATTTTGTTTGTTCTCTGTGAACTTTTAGATGTGTTAAAGGCGGCGAATATTAGCAGAGAGTCCTCCTTGTTGGATTCTCTCTTGAATTTCGCCCTTTCCTTCTCTTTGCGAGTCTCGTAGAGAACAAGCACTCGTTCGCCGTCCCTGACGACGCAACCCGCGCAGAAGACATCCACCAAACGGTGTTACACAATCACCTTGTGTGAAGTTCTTGCGGAAAACTACTCGTTGGCATTTTTTCTTGAATTCCCTTTTAGATCTATGGATGTATGCGTCCGTCTTGCCCTGTGGCTCCTCTGGGGACTCCTCCTGCACCAGGGCCAGAGCCTCAGCCATAGTCACAGTGAGAAGGCGACAGGAACCAGCTCGGGCGCCGGTTTAAACGACCCTAGCAAAGACTCAAAAGCTCAGGTGTCCGCTGCCGAGGCTGGCATTACTGGAACATGGTACAATCAGCTCGGGAGCACCTTTATTGTGACTGCTGGAGCCGATGGAGCCCTCACCGGAACATACGAATCTGCTGTGGGAAACGCCGAATCACGGTACGTCCTCACTGGCCGATACGATAGTGCCCCTGCCACCGACGGATCTGGGACTGCCCTGGGATGGACTGTCGCTTGGAAAAACAACTACCGGAATGCTCATTCTGCCACAACATGGAGTGGACAGTACGTGGGAGGCGCTGAGGCTAGAATCAATACACAGTGGCTGCTCACATCTGGCACAACCGAGGCAAATGCTTGGAAATCCACCCTGGTGGGACATGACACATTCACCAAAGTGAAACCCTCCGCCGCTTCAATCGATGCCGCCAAAAAAGCCGGAGTCAACAACGGCAATCCTCTGGATGCCGTCCAGCAGCTCGGACCGGGCAAGCCCATCCCCAACCCCCTGCTGGGCCTGGACAGCACCCACGATGAACTGTGACTTAAGGTCTCTAGTTTTTTTGACAGACCGCTGACGGAATCGCGGACTGGAAAAAGCACGCCTCAAGAGGATAAACACCATTTTTATTTTTGTCTCGCTCCCACGTCCCTCACCATCGGCAGGAACACAGAAAAAAAGTTTTAGTTGTGAGGCTGCCTGGTGCGCGACAAGCAGTTGCGCTTTTTTGTGCCACGGGGTATATCTTTGGTCGCGCTCCTGTCACGACTGTTGTTAGTCATGGACCGGACGATTTCTTCGTATCAGGCACAGAGTCCCGTACACCTGTAACGGGAATGTTTACGAGGCGGCGTGCATCCCGTTCCTCGTCCATCTCGAGTTTTATTTCCCTTTCCTTTGTTCGAGATTCTGCTGTCCAGAACGAGACAGGGAAGCGAAGTGGTAGTGCCAGGAAGGGCGCAGCTTAATTGCTCCTCTTCACCGGATCCACTAGTTCTAGAGCGGCCGCCACCGCGGTGGAGCTCCAATTCGCCCTATAGTGAGTCGTATTACAATTCACTGGCCGTCGTTTTACAACGTCGTGACTGGGAAAACCCTGGCGTTACCCAACTTAATCGCCTTGCAGCACATCCCCCTTTCGCCAGCTGGCGTAATAGCGAAGAGGCCCGCACCGATCGCCCTTCCCAACAGTTGCGCAGCCTGAATGGCGAATGGGACGCGCCCTGTAGCGGCGCATTAAGCGCGGCGGGTGTGGTGGTTACGCGCAGCGTGACCGCTACACTTGCCAGCGCCCTAGCGCCCGCTCCTTTCGCTTTCTTCCCTTCCTTTCTCGCCACGTTCGCCGGCTTTCCCCGTCAAGCTCTAAATCGGGGGCTCCCTTTAGGGTTCCGATTTAGTGCTTTACGGCACCTCGACCCCAAAAAACTTGATTAGGGTGATGGTTCACGTAGTGGGCCATCGCCCTGATAGACGGTTTTTCGCCCTTTGACGTTGGAGTCCACGTTCTTTAATAGTGGACTCTTGTTCCAAACTGGAACAACACTCAACCCTATCTCGGTCTATTCTTTTGATTTATAAGGGATTTTGCCGATTTCGGCCTATTGGTTAAAAAATGAGCTGATTTAACAAAAATTTAACGCGAATTTTAACAAAATATTAACGCTTACAATTTAGGTGGCACTTTTCGGGGAAATGTGCGCGGAACCCCTATTTGTTTATTTTTCTAAATACATTCAAATATGTATCCGCTCATGAGACAATAACCCTGATAAATGCTTCAATAATATTGAAAAAGGAAGAGTATGAGTATTCAACATTTCCGTGTCGCCCTTATTCCCTTTTTTGCGGCATTTTGCCTTCCTGTTTTTGCTCACCCAGAAACGCTGGTGAAAGTAAAAGATGCTGAAGATCAGTTGGGTGCACGAGTGGGTTACATCGAACTGGATCTCAACAGCGGTAAGATCCTTGAGAGTTTTCGCCCCGAAGAACGTTTTCCAATGATGAGCACTTTTAAAGTTCTGCTATGTGGCGCGGTATTATCCCGTATTGACGCCGGGCAAGAGCAACTCGGTCGCCGCATACACTATTCTCAGAATGACTTGGTTGAGTACTCACCAGTCACAGAAAAGCATCTTACGGATGGCATGACAGTAAGAGAATTATGCAGTGCTGCCATAACCATGAGTGATAACACTGCGGCCAACTTACTTCTGACAACGATCGGAGGACCGAAGGAGCTAACCGCTTTTTTGCACAACATGGGGGATCATGTAACTCGCCTTGATCGTTGGGAACCGGAGCTGAATGAAGCCATACCAAACGACGAGCGTGACACCACGATGCCTGTAGCAATGGCAACAACGTTGCGCAAACTATTAACTGGCGAACTACTTACTCTAGCTTCCCGGCAACAATTAATAGACTGGATGGAGGCGGATAAAGTTGCAGGACCACTTCTGCGCTCGGCCCTTCCGGCTGGCTGGTTTATTGCTGATAAATCTGGAGCCGGTGAGCGTGGGTCTCGCGGTATCATTGCAGCACTGGGGCCAGATGGTAAGCCCTCCCGTATCGTAGTTATCTACACGACGGGGAGTCAGGCAACTATGGATGAACGAAATAGACAGATCGCTGAGATAGGTGCCTCACTGATTAAGCATTGGTAACTGTCAGACCAAGTTTACTCATATATACTTTAGATTGATTTAAAACTTCATTTTTAATTTAAAAGGATCTAGGTGAAGATCCTTTTTGATAATCTCATGACCAAAATCCCTTAACGTGAGTTTTCGTTCCACTGAGCGTCAGACCCCGTAGAAAAGATCAAAGGATCTTCTTGAGATCCTTTTTTTCTGCGCGTAATCTGCTGCTTGCAAACAAAAAAACCACCGCTACCAGCGGTGGTTTGTTTGCCGGATCAAGAGCTACCAACTCTTTTTCCGAAGGTAACTGGCTTCAGCAGAGCGCAGATACCAAATACTGTTCTTCTAGTGTAGCCGTAGTTAGGCCACCACTTCAAGAACTCTGTAGCACCGCCTACATACCTCGCTCTGCTAATCCTGTTACCAGTGGCTGCTGCCAGTGGCGATAAGTCGTGTCTTACCGGGTTGGACTCAAGACGATAGTTACCGGATAAGGCGCAGCGGTCGGGCTGAACGGGGGGTTCGTGCACACAGCCCAGCTTGGAGCGAACGACCTACACCGAACTGAGATACCTACAGCGTGAGCTATGAGAAAGCGCCACGCTTCCCGAAGGGAGAAAGGCGGACAGGTATCCGGTAAGCGGCAGGGTCGGAACAGGAGAGCGCACGAGGGAGCTTCCAGGGGGAAACGCCTGGTATCTTTATAGTCCTGTCGGGTTTCGCCACCTCTGACTTGAGCGTCGATTTTTGTGATGCTCGTCAGGGGGGCGGAGCCTATGGAAAAACGCCAGCAACGCGGCCTTTTTACGGTTCCTGGCCTTTTGCTGGCCTTTTGCTCACATGTTCTTTCCTGCGTTATCCCCTGATTCTGTGGATAACCGTATTACCGCCTTTGAGTGAGCTGATACCGCTCGCCGCAGCCGAACGACCGAGCGCAGCGAGTCAGTGAGCGAGGAAGCGGAAGAGCGCCCAATACGCAAACCGCCTCTCCCCGCGCGTTGGCCGATTCATTAATGCAGCTGGCACGACAGGTTTCCCGACTGGAAAGCGGGCAGTGAGCGCAACGCAATTAATGTGAGTTAGCTCACTCATTAGGCACCCCAGGCTTTACACTTTATGCTTCCGGCTCGTATGTTGTGTGGAATTGTGAGCGGATAACAATTTCACACAGGAAACAGCTATGACCATGATTACGCCAAGCTCGAAATTAACCCTCACTAAAGGGAACAAAAGCTGGTACCGGGCCCCCCCTCGAGGTCGACGGTATCGAT

**Table S2** – Sequences of RUSH plasmids generated for this study
